# A developmentally regulated TAD overrides intrinsic enhancer-promoter specificity in the Drosophila Hox complex

**DOI:** 10.64898/2026.12.15.771227

**Authors:** Zhibo Ma, Carly R. Duffy, Mathew L. Romine, Haini N. Cai

## Abstract

Boundary elements anchor topologically associating domains (TADs), which partition chromatin and block enhancer-promoter interactions. However, the roles of TADs in gene regulation, especially developmentally regulated TADs, remain poorly understood. The SF1/SF2 boundaries anchor a TAD in early Drosophila embryos, separating the pair-rule gene ftz from the surrounding Hox gene Scr. Deleting either boundary merges the two genes’ early expression patterns through two distinct routes: it abolishes the TAD-mediated bypass that normally delivers distal *Scr* enhancers to their own promoter, and it exposes local early enhancers to both promoters, which then share or hijack them despite promoter preferences established in previous studies. In contrast, late enhancers in the region remain specific to their cognate promoters in both wild-type and TAD-disruption mutants. Notably, the *ftz* TAD forms at the blastoderm stage, coinciding with early enhancer activity, and progressively decays thereafter as late enhancers become active. These results suggest that TAD constraint, rather than promoter preference, is the main determinant of promoter selection. Developmentally regulated TADs offer a plausible route by which diverse enhancers can be recruited for patterning during evolution.

**Summary statement:** A transient chromatin domain redirects diversity enhancers irrespective of their promoter preference in the early fly embryo

## Introduction

Chromatin loops or TAD structures are the building blocks of genomic architecture. They are anchored at the base by boundary elements, or insulators, which impede the spread of silent chromatin and block enhancer-promoter interactions [1–6]. Boundary-tethered loops have also been proposed to promote long-range enhancer-promoter interactions by looping out the intervening DNA [7–12]. Importantly, genomic architecture has been shown to vary in different tissues and developmental stages [13–18]. These properties suggest TAD organization may play a role in gene regulation. Despite these implications, the mechanisms regulating TAD formation during development remain poorly understood. Several broadly distributed chromatin proteins, including the conserved CTCF, CP190, and cohesins, form the core of many TAD boundary complexes [19, 20]. It remains unclear how these proteins’ occupancy is regulated to establish developmental- and cell-type-specific TADs. It is also unclear whether TAD structure actively modulates enhancer-promoter interactions or merely correlates with them.

To address these questions, we investigated the in vivo function of a developmentally regulated TAD in the *Drosophila* Antennapedia Hox complex (ANT-C, Figure 1A, [9, 21]). Tethered by the SF1 and SF2 boundaries, the TAD encloses the non-Hox gene fushi tarazu (ftz), separating it from the surrounding Hox genes Sex combs reduced (Scr) and Antennapedia (Antp) (Fig. 1A) [22–24]. A distinctive feature of the ftz TAD is that it forms transiently in early embryos, when multiple enhancers activate ftz and its neighboring Hox genes. Previous Micro-C studies show that SF1-SF2 connectivity peaks at the cellular blastoderm stage (stage 5, 2-3 hpf) and is significantly reduced by stages 10-11 (5-7 hpf) [25]. We have further shown that SF1-SF2 contact decreases by more than 50% from 4-8 hpf to 10-14 hpf, and that this opening of the ftz TAD coincides with increased access between the ftz and Scr domains [26]. These findings suggest that the ftz TAD physically and functionally segregates enhancer-promoter interactions into the *ftz* and *Scr* domains in early embryos (Figure 1B).

**Figure 1.**
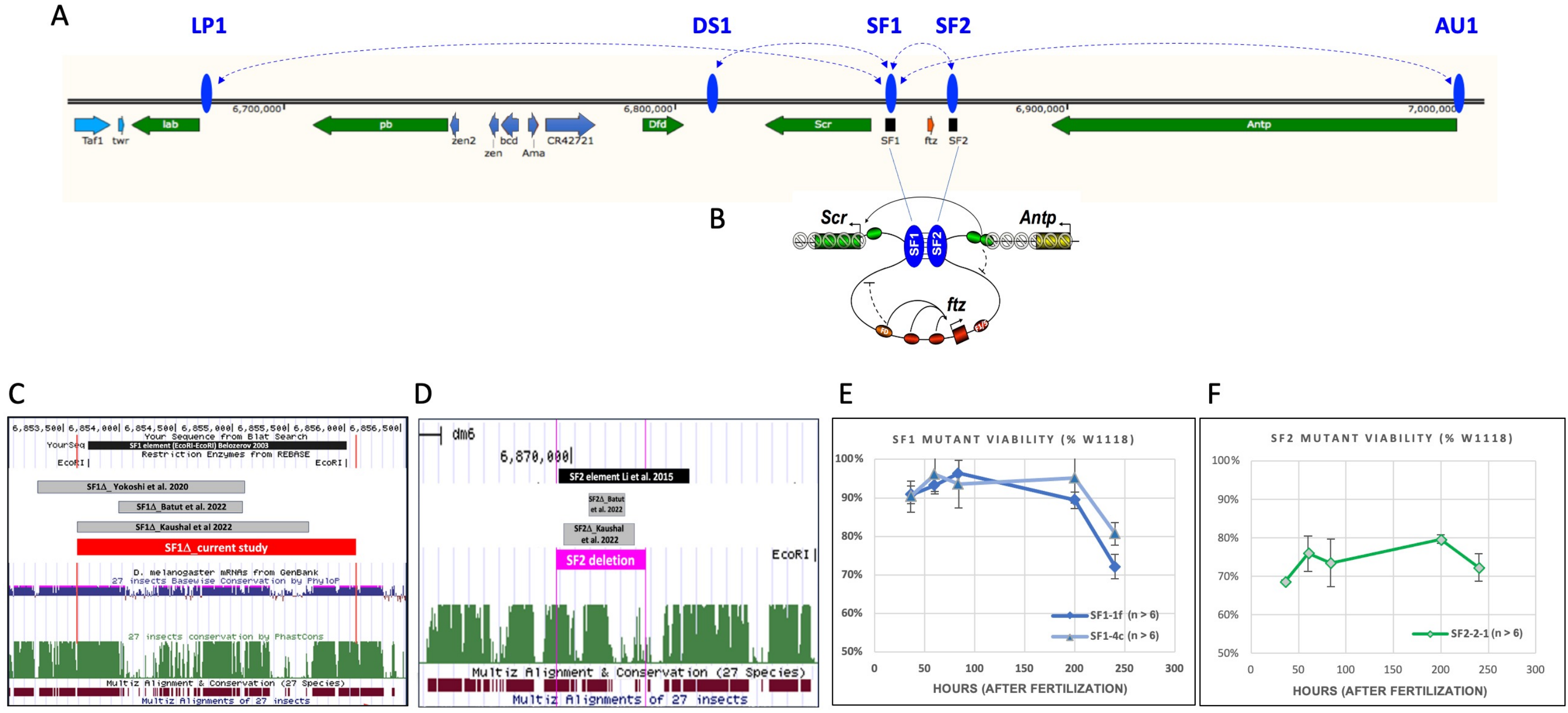
Disruption of the ftz TAD reduces viability at multiple developmental stages (A) Schematic diagram of the Drosophila Antennapedia complex (ANT-C). Green arrows indicate the location and orientation of the homeotic genes. The red arrow indicates the location and orientation of the ftz gene. Blue arrows indicate the location and orientation of other non-homeotic genes. Vertical blue ovals represent the SF1 boundary and <u>S</u>F1-Interacting <u>E</u>lements (SIEs). Long curved arrows represent interactions between SIEs. (B) The ftz TAD, formed by SF1-SF2 interaction, divides Scr and ftz genes into independent regulatory domains. Green ovals: Scr enhancers; red ovals: ftz enhancers. Black curved arrow within the ftz TAD: ftz enhancer-promoter interactions. Black curved arrow above SF1 and SF2: Scr distal enhancers bypassing the ftz TAD to interact with the Scr promoter. (C) Drosophila dm6 G-browser view of SF1 and SF1-related deletions. Black horizontal bar on top: 2.3 kb SF1 (EcoRI fragment) defined in Belozerov et al [21]. Red horizontal bar at the bottom: 2.44 kb SF1 deletion presented in the current study. Grey horizontal bars in the middle: SF1 deletions in previous studies. Bottom: indicators of evolutionary conservation surrounding SF1. (D) G-browser (dm6) view of SF2 and SF2-related deletions. Black horizontal bar on top: 3.5 kb SF2 defined in Li et al [9]. Pink horizontal bar at the bottom: 1.36 kb SF2 deletion presented in the current study. Grey horizontal bars in the middle: SF2 deletions in previous studies. Bottom: indicators of evolutionary conservation surrounding SF2. (E) Reduced viability of homozygous SF1Δ lines. Horizontal axis: developmental time in hours post-fertilization. Vertical axis: relative viability as a percentage of wild-type control (w^1118^). (F) Reduced viability of homozygous SF2Δ line. Horizontal axis: developmental time in hours post-fertilization. Vertical axis: relative viability as a percentage of wild-type control (w^1118^).

In the current study, we tested this hypothesis by deleting the SF1 or SF2 boundary using CRISPR-Cas9. Both SF1 and SF2 deletions led to dramatic misregulation of *ftz* and *Scr* and reduced viability in multiple developmental stages. In early embryos, deleting either boundary disrupted the ftz TAD and caused a merged expression pattern of both ftz and Scr genes. First, we observed extensive “shared use” of early ftz enhancers by both *ftz* and *Scr* promoters, despite their different core motifs. Second, deleting either boundary interrupted the bypass of the Scr distal enhancers, which normally activate Scr across the ftz domain. Instead, these enhancers are captured by the ftz promoter (enhancer hijack) or activate both genes (enhancer share). Third, the late enhancers in the region remain specifically engaged to their cognate promoters and are unaffected by the loss of the *ftz* TAD. Our findings indicate that TAD organization, rather than promoter preferences, plays a key role in defining enhancer-promoter selection. Thus, TAD structures may allow diverse enhancers to be co-opted for pattern formation during evolution.

## Results

### Disruption of the SF1 and SF2 chromatin boundary elements is detrimental to Drosophila development

To test the in vivo function of the SF1 and SF2 boundaries, we deleted SF1 and SF2 from their native genomic loci using CRISPR/Cas9-mediated genome engineering [27]. The extent of each deletion was based on the DNA elements defined in our original enhancer-blocking and chromatin conformation capture (3C) assays (black bars, Fig. 1C-D; for more details see Fig. S1 and methods; also see primer sequences in Table S1) [21, 26, 28]. The deletions in the current study are more extensive than those in several previous studies, in order to cover additional evolutionarily conserved sequences or key boundary protein sites (Fig. 1D) [29–31]. As a result, we observed novel phenotypes. For example, SF1 mutants showed a significant reduction in viability, especially in late development (Fig. 1E). This may result from misregulation of *ftz* and the neighboring *Scr* gene, which are important for segmental development and cell-fate specification. SF2 mutants, by contrast, showed reduced hatching (68% of w^1118^), indicating that a substantial fraction of mutant embryos fail to complete embryogenesis (Fig. 1F). This could result from acute defects from misregulation of early genes, or developmental defects that affect fertility or behavior in late development. Although both deletions disrupt the ftz TAD and produce overlapping defects in early gene regulation, each boundary also interacts with its own set of partners, which may explain their distinct phenotypes. Despite these defects, we were able to recover and maintain homozygous mutant stocks for both SF1 and SF2 deletions. This is consistent with several previous studies, in which SF1 or SF2 deletions were viable for developmental and genomic analysis [29–31].

### SF1 deletion dysregulates *Scr* and *ftz* in early embryos

The Scr and ftz genes are activated in multiple stages and tissues by different enhancers (Fig. 2, middle panel; also see Table S2). In wild-type embryos, *Scr* begins transcription at stages 5-6 in the labial region (Fig. 2A), driven by the early enhancer (EE, Fig. 2C) and distal labial/T1 enhancer (L/T1d, Fig. 2C), both located distal to the ftz TAD [23, 24, 30, 32–34]. At stages 7-8, Scr labial expression is reinforced by a set of late-onset labial/T1 enhancers near the Scr promoter (L/T1p) and expands into thoracic segment 1 (T1) (Fig. 2C, 2D, 2F). The distal enhancers “bypass” the ftz region via the ftz TAD (“Bypass”, Fig. 2C) [9, 26, 29, 30]. Further, tethering elements located near the Scr promoter and distal regulatory region may also facilitate these enhancers [30, 35, 36]. The Scr expression in labial and T1 tissues after stages 13-14 is maintained by PcG- and Trx-G-mediated mechanisms (Fig. 2L, 2N)[24, 32–34, 37–39]. The neighboring *ftz* gene, meanwhile, is activated at stage 5 in a distinct seven-stripe pattern by the zebra (Z) and *ftz* distal (FD) enhancers (Z, FD, Fig. 2B-C) [36, 40, 41]. The pattern is maintained from stage 7 via autoregulation by the AE1 enhancer (A, Fig. 2E; [40]). At stage 9, ftz expression is reduced in the epidermis (Fig. 2G), and reignites at stages 10-11 in the neuroblasts and later in the central nervous system (CNS), driven by the neurogenic (N) enhancer (N, Fig. 2I, [42]). This CNS expression lasts until stage 13 (Fig. 2K) and fades away soon after (Fig. 2M). After germband retraction, Polycomb-group/Trithorax-group (PcG/TrxG) proteins maintain Scr expression, while ftz expression declines [43]. Despite the close juxtaposition of Scr and ftz promoters and enhancers, the two genes are regulated independently. The transcription driven by these early enhancers in the Scr-ftz region coincides with ftz TAD formation, which peaks at stage 5, decreases at stages 10-11, and subsides after stage 15 (Fig. 2C, 2N) [30].

**Figure 2.**
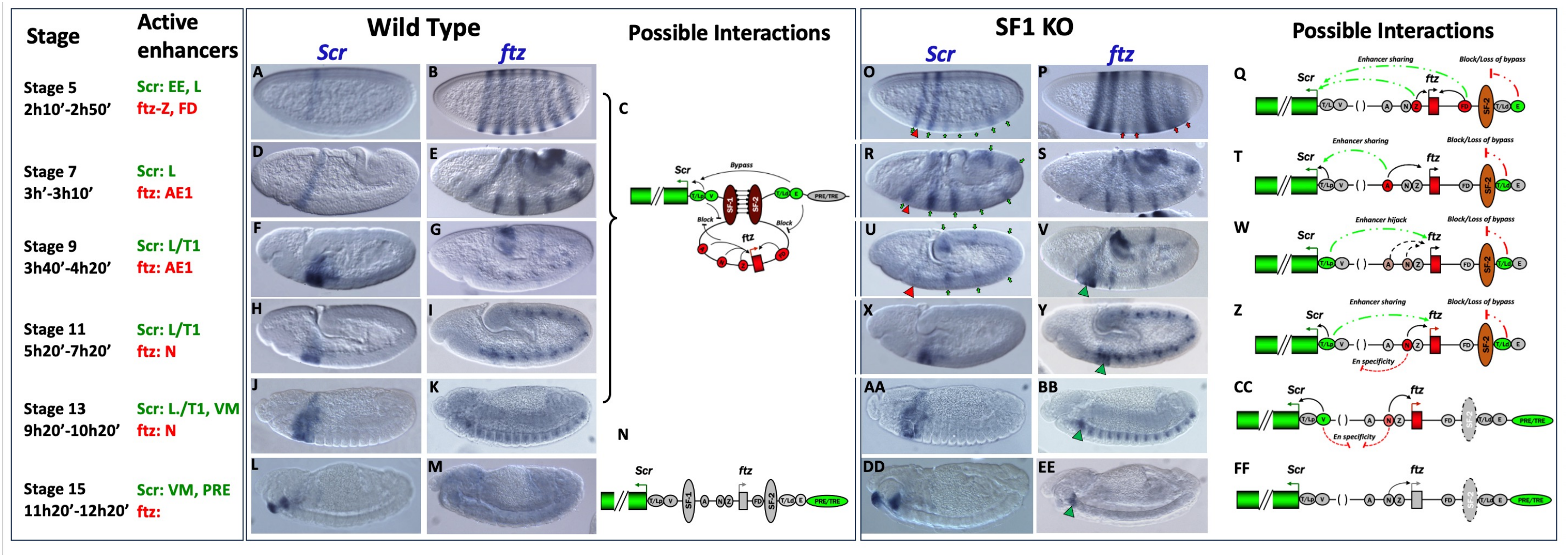
SF1 deletion dysregulates Scr and ftz genes Left panel: Developmental stages and time (hours post-fertilization) [58] and enhancers active at the indicated stage: green, Scr enhancers: EE (E), labial/T1 proximal (L/T1p), labial/T1 distal (L/T1d), VM (V), and Polycomb Response Element (PRE); red, ftz enhancers: zebra (Z), ftz distal (FD), AE1 (A), and neurogenic (N). Middle panel: Scr and ftz expression patterns at different developmental stages in wild-type embryos (A-N). Left column: representative Scr expression pattern by whole-mount RNA in situ hybridization at the indicated stage. Middle column: representative ftz expression pattern by whole-mount RNA in situ hybridization at the indicated stage. Right column: top, a composite of hypothetical regulatory interactions during early stages. Green rectangle and green circles: the Scr gene and active Scr enhancers at early stages; red rectangle and red circles: the ftz gene and active ftz enhancers at the indicated stage. Grey circles: inactive enhancers. Vertical ovals: the SF1 and SF2 boundaries. Black curved arrows: active enhancer-promoter interactions. Blunted arrows: blocked or disrupted interactions. Bottom: hypothetical regulatory interactions during the late stage. Green rectangle and green circles: Scr gene and active Scr PRE at the late stage; Grey rectangle and grey circles: inactive genes and enhancers. Grey vertical ovals: non-interacting SF1 and SF2 boundaries. Right panel: Scr and ftz expression patterns at different developmental stages in SF1 deletion embryos (O-FF). Left column: Scr expression; Middle column: ftz expression; Right column: hypothetical regulatory interactions at each stage. Green arrows or arrowheads indicate ectopic or increased levels of expression; Red arrows or arrowheads indicate loss or reduced levels of expression. Parenthesis: deletion of SF1. Other symbols are as in the middle panel.

In SF1-deletion embryos (Fig. 2, right panel), Scr is expressed in a “ftz-like” pattern at stage 5, shown by multiple ectopic stripes posterior to its normal expression domain (Fig. 2O, green arrows; for quantitation, see Fig. S2A). In particular, the first stripe of the Scr pattern corresponds to the position of ftz stripe 1, rather than the normal Scr expression in the labial region (red arrowhead, Fig. 2O). This suggests that the Scr EE enhancer is blocked by the remaining SF2 and its “bypass” to the Scr promoter is disrupted (“Block/Loss of bypass”, Fig. 2Q [29, 31, 42]). At the same time, ftz is expressed in a seven-stripe pattern similar to that in the wild type (Fig. 2P). This indicates that without SF1, the ftz Z and FD enhancers activate both Scr and ftz genes (“Enhancer sharing”; long green dashed arrows, Fig. 2Q, also see Fig. S2A for quantitation). Several ftz stripes in the abdominal regions are weaker than the control, possibly due to local repressors associated with the Scr enhancers (Fig. 2P). During stage 7, both Scr and ftz are activated by the autoregulatory AE1 enhancer, again an indication that AE1 is shared between ftz and Scr promoters (green arrows, Fig. 2R; long green dashed arrow, Fig. 2T). At stage 9, as the AE1 pattern weakens, ftz is strongly activated in the labial/T1 regions (green arrowheads, Fig. 2V, compare to Fig. 2G, also see Fig. S2B for quantitation), while Scr expression remains absent in these tissues (red arrowhead, Fig. 2U, compare to Fig. 2F). This result suggests that the ftz promoter has exclusively captured or “hijacked” the late-onset L/T1p enhancers near the Scr promoter (“Enhancer hijack”; Fig. 2W) [24, 32, 39, 44, 45]. The enhancer-sharing phenomenon shows that the ftz TAD plays a key role in protecting the Scr and the ftz promoters from each other’s enhancers. At stage 11, both ftz and Scr are expressed in the labial/T1 regions, suggesting that both the proximal and/or even the distal L/T1d enhancers are shared by the two promoters (Fig. 2X–Y, compare to Fig. 2H-I, “Enhancer sharing”, Fig. 2Z). This ectopic ftz expression persists through stage 15 (green arrowheads, Fig. 2Y, 2BB, and 2EE), possibly maintained by the PcG mechanisms.

Two local enhancers are exceptions to this “sharing” behavior: the ftz neurogenic (N) enhancer, which activates ftz in stages 11–13 in the central nervous system (Fig. 2J-K; Fig. S3A), and the Scr VM enhancer, which activates Scr during stages 13-15 in the visceromesoderm (Fig. S3G). The ftz N enhancer specifically activates ftz but not Scr in wild-type (Fig. 2K, Fig. S3A), and both SF1 mutants (Fig. 2X-Y, 2AA-BB, Fig. S3C; “Enhancer specificity”, Fig. 2CC) and SF2 mutants (Fig. S3E). Conversely, the VM enhancer specifically activates Scr but not ftz in wild-type (Fig. S3G-H), SF1 mutants (Fig. S3I-J), and SF2 mutants (Fig. S3K-L). Both N and VM are late enhancers, functioning at a time when the ftz-TAD begins to unravel. These enhancers appear to rely on their own intrinsic properties for promoter selection. After germband retraction, Scr and ftz expression patterns resemble those in the wild type, except for weak ectopic ftz expression in the head (green arrowhead, Fig. 2AA-FF) [43].

Taken together, our results show that removing SF1 abolished the ftz TAD domain and, with it, the bypass of the Scr distal L/T1d enhancers. Loss of the TAD also exposed both Scr and ftz promoters to all enhancers in the region. As a result, the ftz Z, FD, and AE1 enhancers and the Scr L and T1 enhancers become shared between the two promoters or switch to a non-cognate promoter. This result is notable, as previous studies suggested that these enhancers selectively interact with their cognate promoters because they prefer certain core promoter motifs (Table S2). For example, Z and AE1 were shown to preferentially interact with TATA-containing promoters, such as the ftz promoter, whereas L/T1d preferentially interacted with TATA-less promoters, such as the Scr promoter [46–48]. Our genomic deletion results show that the ftz TAD plays a critical role in enforcing enhancer-promoter selection despite their intrinsic core-promoter preferences. These results also indicate that the SF1 deletion does not affect the function of the Scr VM and ftz N enhancers, as these late enhancers may not function in the same time window as the ftz TAD.

### SF2 deletion redirects Scr distal enhancers to ftz

We next asked whether removing SF2 led to a similar or complementary phenotype in local gene regulation. The overall effect of SF2 deletion is less severe than that of SF1 but includes some unique features (Fig. 3). At stages 5-7, Scr is weakly activated in a multi-striped pattern (green arrows, Fig. 3M). As in SF1 mutants, the multi-stripe expression resembles the ftz zebra pattern, indicating that without SF2, bypass of the Scr distal enhancers is disrupted (red X, Fig. 3O). The weak zebra pattern suggests that without SF2, the remaining SF1 boundary can largely block the intergenic ftz enhancers like Zebra, FD, and AE1, possibly through its interactions with other boundaries in the ANT-C (“Block?”, Fig. 3O) [9]. From stages 6-7, Scr is expressed in the labial/T1 segments, likely by the shadow L/T1p enhancers near the Scr promoter [24, 32]. It is possible that other bypass or tether mechanisms facilitate the Scr distal enhancers in the absence of the ftz TAD [30, 35, 36]. This expression resembles that in wild-type embryos and persists until stage 13 (Fig. 3P, 3S, and 3V). In later development, PcG/Trx-G proteins maintain Scr expression (Fig. 3Y and 3BB).

**Figure 3.**
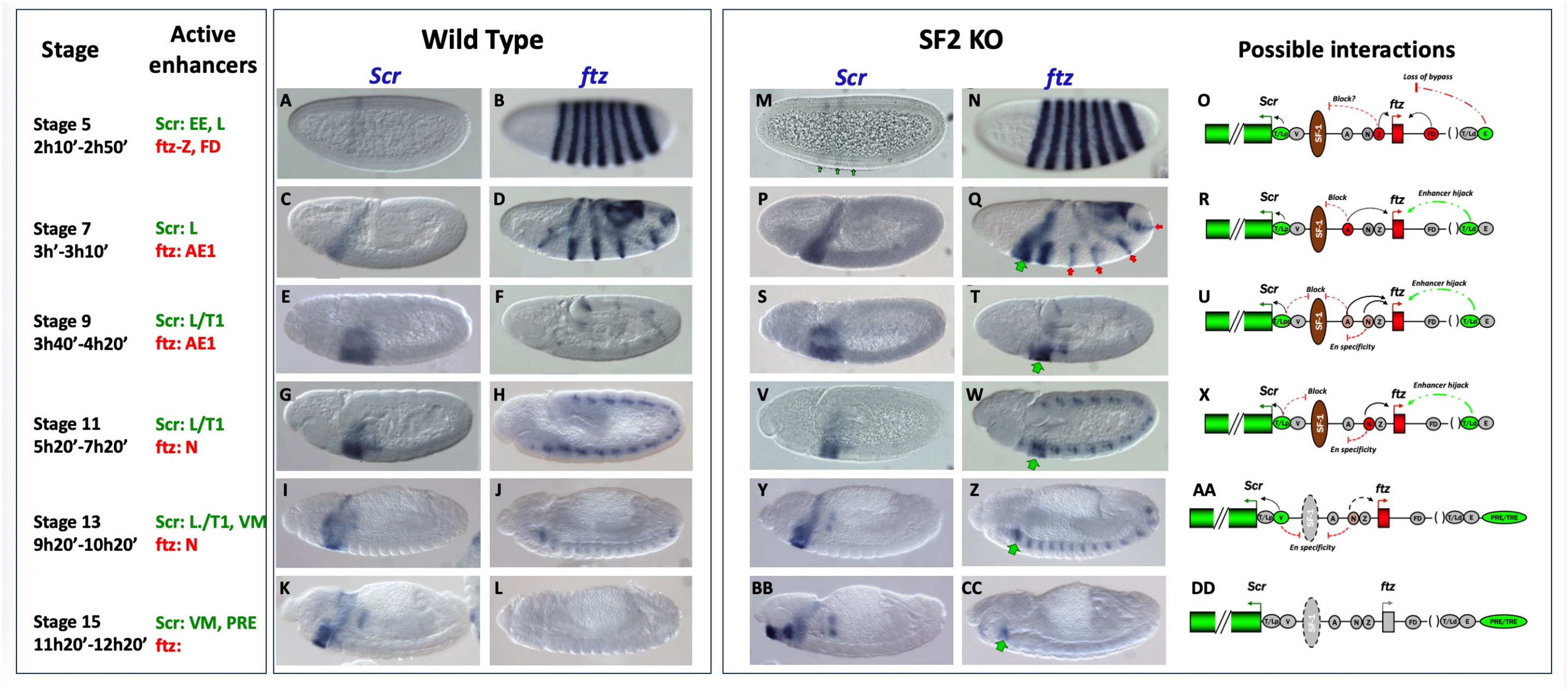
SF2 deletion dysregulates Scr and ftz genes Left panel: Developmental stages and time, as in Fig. 2 Middle panel: Scr and ftz expression patterns at different developmental stages in wild-type embryos (A-L). Right panel: Scr and ftz expression patterns at different developmental stages in SF2 deletion embryos (M-DD). Left column: Scr expression; Middle column: ftz expression; Right column: hypothetical regulatory interactions at each stage. Parenthesis: deletion of SF2. Other symbols are as in Fig. 2.

During this period, ftz is ectopically activated in the labial/T1 region besides its normal expression domain (green arrows, Fig. 3Q, 3T, and 3W; see Fig. S4 for quantitation). This ectopic activation is likely driven by the distal L/T1d enhancers in the absence of SF2 (green dashed arrow, Fig. 3R, 3U, and 3X). As seen in SF1 mutants, the ftz expression is also repressed in the abdomen, possibly reflecting AE1’s sensitivity to repressors associated with the Scr enhancers (red arrows, Fig. 3Q). This ectopic expression persists to late embryogenesis, possibly maintained by Scr-associated PRE (Fig. 3Z and 3CC).

Taken together, the major defect caused by SF2 deletion is the ectopic activation of the ftz gene in the labial/T1 tissues by the Scr distal enhancers. The SF2 deletion disrupted bypass of these distal enhancers to Scr but opened their access to, and their capture by, the ftz promoter. This phenotype is complementary to that seen in the SF1 mutant, where the main defect is ectopic Scr activation by the ftz intergenic enhancers.

## Discussion

### Disruption of the ftz TAD abolishes the regulatory independence between Scr and ftz

TADs or chromatin loops are the basic unit of genomic architecture. Recent studies suggest that this organization varies across tissues and developmental stages. An important question is whether these TADs and their changes direct local gene regulation or simply correlate with it. The ftz TAD in the Drosophila Antennapedia Hox complex is a unique model for developmental regulation of genomic architecture. The interaction between SF1 and SF2, the two boundaries that tether the ftz TAD, peaks during zygotic gene activation (2-3 hpf), declines significantly by stages 10-11, and further dissipates after stage 15 [9, 30]. To understand the function of the ftz TAD, we deleted SF1 or SF2 using CRISPR/Cas9. Compared with previous work that disrupted the *ftz* TAD, our deletions were more extensive, covering evolutionarily conserved sequences defined in the original study and revealing previously unreported phenotypes. [9, 21]. Deleting either boundary merges the two genes’ early expression patterns by two distinct routes: it abolishes the TAD-mediated bypass that normally delivers the distal *Scr* enhancers to their own promoter, and it exposes local early enhancers to both promoters, which then share or hijack them. By tracking enhancer-promoter interactions in and around the TAD across developmental stages, we found that all early enhancers, despite their previously established promoter preferences, were redirected or shared between the neighboring genes once the TAD was gone. Late enhancers, which become active as the TAD decays, were unaffected by the TAD disruption. These results indicate that the TAD structures enforce enhancer-promoter interactions, rather than merely correlating with them. These findings also reconcile a long-standing discrepancy between enhancer-promoter specificity measured in transgenic reporters and the behavior of the same elements in their native context.

### Multiple mechanisms ensure Scr expression in the labial and T1 segments

Labial and T1 are the segments along the A-P axis where Scr functions as a homeotic gene. Studies, including the current work, suggest that multiple redundant mechanisms ensure Scr expression in these tissues. First, the distal labial (L) and EE (E) enhancers drive early Scr expression in the labial segment at stage 5. This is followed by the T1 enhancer-mediated Scr activation in the T1 segment at stages 9-11 [23, 24, 30]. A second set of labial/T1 enhancers (L/T1p) located near the Scr promoter also contributes to Scr activation in these tissues, possibly at a later stage [23, 24, 32]. Our data show that the distal L/T1d enhancers depend on the ftz TAD to bypass the ftz domain. SF1 deletion delayed Scr expression in the labial/T1 tissue. This could be due to loss of contact with the distal enhancers and the late onset of the proximal enhancers. Indeed, these enhancers appear to be captured by ftz before becoming shared by ftz and Scr. A third mechanism that facilitates distal enhancer interactions involves an independent tether system consisting of the Scr promoter-proximal and distal elements (PTE and DTE), which targets Scr distal enhancers to the Scr promoter in transgenic models. Importantly, the PTE-DTE connectivity appears to outlast the ftz TAD and is unaffected by SF1 or SF2 deletions [30, 35]. Thus, the ftz TAD may play a critical role in targeting the Scr distal enhancers during stages 5-9. The late restoration of Scr expression in the labial/T1 tissues could result from the tether system, the proximal enhancers, or a combination of both. Together, these observations suggest that multiple redundant mechanisms safeguard the regulatory independence of Scr and ftz in this compact genomic interval.

### TAD constraint is critical for enhancer-promoter selection

A novel observation from this study is the flexibility, or promiscuity, by which early enhancers in the region engage nearby promoters. Although most of these early enhancers have been shown in transgenic models to select their cognate promoters based on preferences for certain core promoter motifs, our current study indicates that these early enhancers switch their promoter selection and become hijacked or shared in the absence of the ftz TAD. For example, the ftz AE1 enhancer was shown to selectively interact with TATA-containing promoters such as ftz and even-skipped (eve) promoters, and not with TATA-less Scr and white promoters [46, 48]. A similar preference was shown for the ftz FD enhancer [36]. However, in SF1 mutants, these ftz enhancers, including the ftz zebra and AE1 enhancers, can simultaneously activate both Scr and ftz genes (enhancer share). Another example is the Scr distal labial/T1d enhancers, which were shown to preferentially activate Scr-CAT over ftz-lacZ [35]. In the SF2 mutant, this enhancer engages the ftz promoter exclusively or is shared between ftz and Scr. A similar conclusion can be drawn for the Scr proximal L/T1p enhancers.

These results suggest that enhancer-promoter specificity is highly dependent on the 3D genomic architecture (see model in Fig. 4). Although promoter motifs and enhancer- or promoter-competition all contribute to the enhancer-promoter preferences, it is the TAD structure and boundary function that enforce the final promoter selection (Fig. 4A) [49]. As development proceeds, the TAD structure dissolves as the early enhancers become inactive; the late enhancers rely on their intrinsic preferences for promoter selection (Fig. 4B). Disruption of TAD structure leads to non-selective activation of neighboring genes by these early enhancers (Fig. 4C).

**Figure 4.**
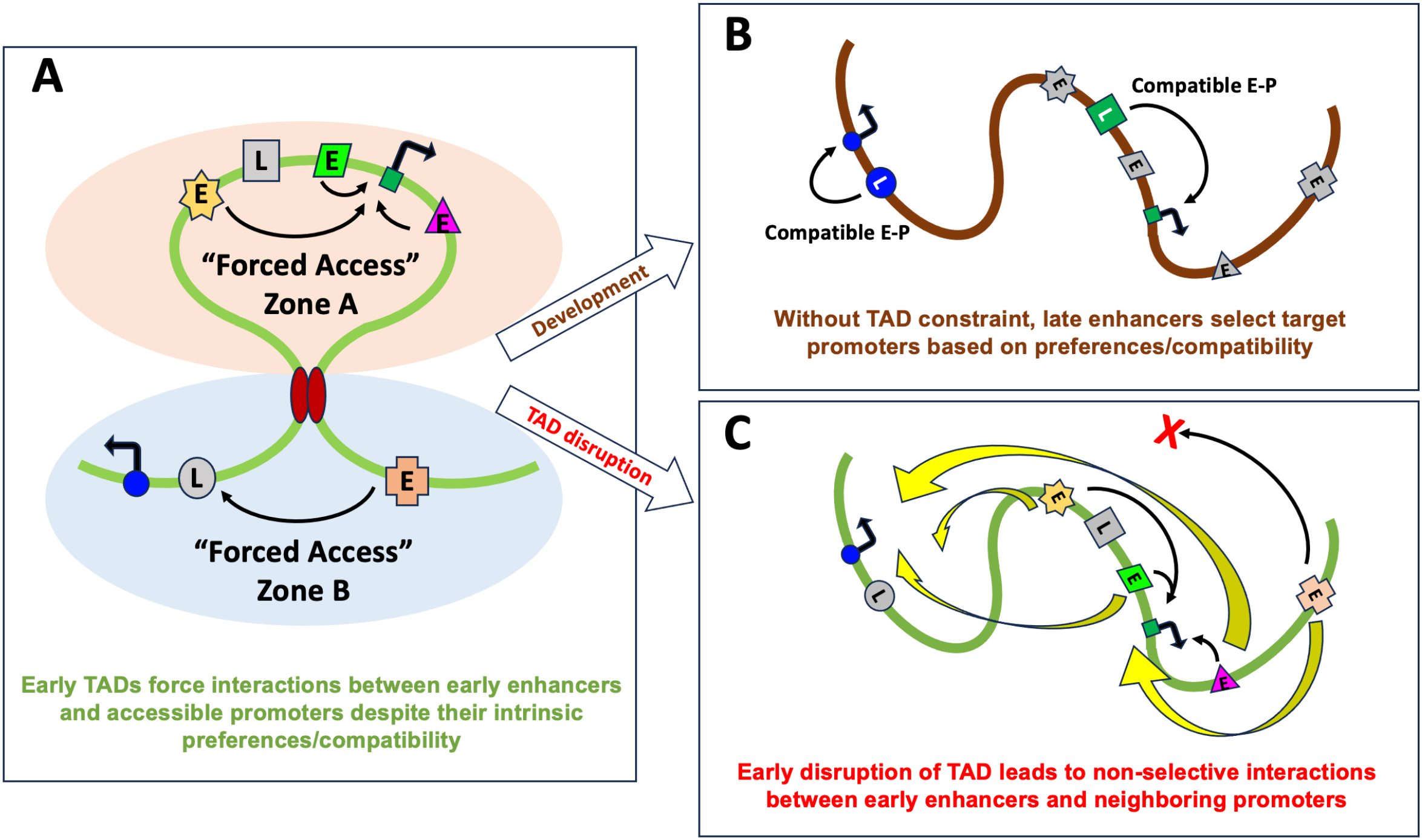
A model for the potential function of a developmentally regulated TAD. A. TAD formation during early development forces early enhancers to interact with the promoter within the same TAD, irrespective of their preferences. Shaded oval background, neighboring TAD domains; Thick green cable: chromatin fibers; Thick black arrows on colored blocks: promoters with different motifs; Other colored shapes: active early enhancers with flexible promoter preferences; Grey colored shapes: inactive late enhancers; Thin black curved arrows: interactions between enhancers and promoters. B. TAD loss during development permits late enhancers to interact with compatible promoters. Thick brown cable: chromatin fibers; Colored shapes: active late enhancers with promoter preferences; Thin black curved arrows: interactions between compatible enhancers and promoters. C. TAD loss during early development allows early promiscuous enhancers to interact with multiple promoters. Thick green cable: chromatin fibers; Colored shapes: active early enhancers with flexible promoter preferences; Yellow curved arrows: interactions between enhancers and multiple promoters (enhancer sharing). Red X, loss of enhancer bypass by TADs.

### Function of developmentally regulated TADs

Two enhancers in the Scr-ftz interval are exceptions to this flexible behavior: the Scr VM and the ftz N enhancers. They specifically interact with their own cognate gene promoters in wild-type and both SF1 and SF2 mutants. This indicates that promoter selection for these two enhancers relies on their compatibility with the neighboring promoters. Compared to the promiscuous enhancers, which are all early acting, these two enhancers are late-acting: ftz N at stages 11-13 and Scr VM from stages 13-15. Notably, the timing of the ftz TAD formation appears to correlate with the activity of these promiscuous enhancers. The ftz TAD is essential for local gene regulation, as it limits access of “non-cognate” promoters to these non-selective enhancers. Although the mechanism that dissolves the ftz TAD is still unknown, late enhancers in the region appear to rely on their intrinsic specificity for promoter selection. Our findings also suggest that genome organization in TAD units provides a mechanism that realigns interactions between regulatory elements despite their intrinsic preferences, allowing diverse patterning modules to be recruited during evolution.

## Materials and methods

### CRISPR/Cas9 deletion of boundary elements

CRISPR-Cas9 mediated knockout was generated according to an established protocol (for details see Fig. S1) [27]. Briefly, the gRNA sequences were generated by high-fidelity PCR (see Table S1 for primer sequences) and joined into the BbsI site in attB-targeting vector pCFD4 (Addgene 49411, Fig. S1) using ligase-independent cloning [50]. We verified the pCFD4-gRNA constructs by Sanger sequencing using the following primer: GACACAGCGCGTACGTCCTTCG. Transgenes were introduced into the attP2 site in phiC-31 integrase-expressing embryos by microinjection. Homozygous transgenic males expressing gRNAs were crossed to homozygous actin5C-cas9 virgin females. F1 males were crossed with a double balancer fly, and stable knockout events were PCR screened in F2 males with the screening primer (GACACAGCGCGTACGTCCTTCG) (see Table S1 for complete primer sequences). The knockout lines were backcrossed for multiple generations and maintained as homozygous stocks.

### Viability test

Two hundred females and 150 males of control or mutant parents were fed on 20% apple juice-2% agar yeast paste (AJ-yeast) for three days in collection bottles. Eggs were collected from 4-day-old parents at 1-hour intervals on AJ-yeast plates at 25 °C. One hundred control (w^1118^) and mutant (SF1 or SF2) eggs were placed on a fresh AJ plate and cultured in 100mm humidity chambers (Petri dish) at 25 °C. Fresh yeast paste was supplemented daily to the center of the AJ plates. The number of surviving animals was counted at 36hr (1st instar), 60hr (2nd instar), 96hr (3rd instar), 168hr (pupae), and 264hr (adults)(N>3). Viability score is calculated as survival rate against the w^1118^ control.

### Whole-mount RNA in situ hybridization

Endogenous Scr and ftz expression in developing Drosophila embryos was detected by whole-mount in situ hybridization with digoxigenin-UTP-labeled antisense RNA probes. Expression patterns were visualized by colorimetric reaction following incubation with anti-digoxigenin antibody conjugated to alkaline phosphatase [51, 52]. The same concentrations of the antisense probes were used in control and mutant hybridization experiments. Hybridization was carried out at 55°C for 18 hours in a 60-microliter final volume. Colorimetric staining was developed at room temperature for the same length of time in control and mutant experiments. Twenty to thirty embryos at the appropriate developmental stages were scored in double-blind fashion for target gene expression and categorized as undetectable (0%), weak (<20%), moderate (20-60%), or strong (>60%) expression relative to the peak wild-type expression level.

## Author contributions

Conceptualization: H.N.C.; Investigation: Z.M., C.D., M.R.; Writing – original draft: H.N.C.; Writing – review & editing: all authors.

## Data availability

All relevant data can be found within the article and its supplementary information.

---

**Table S1.**
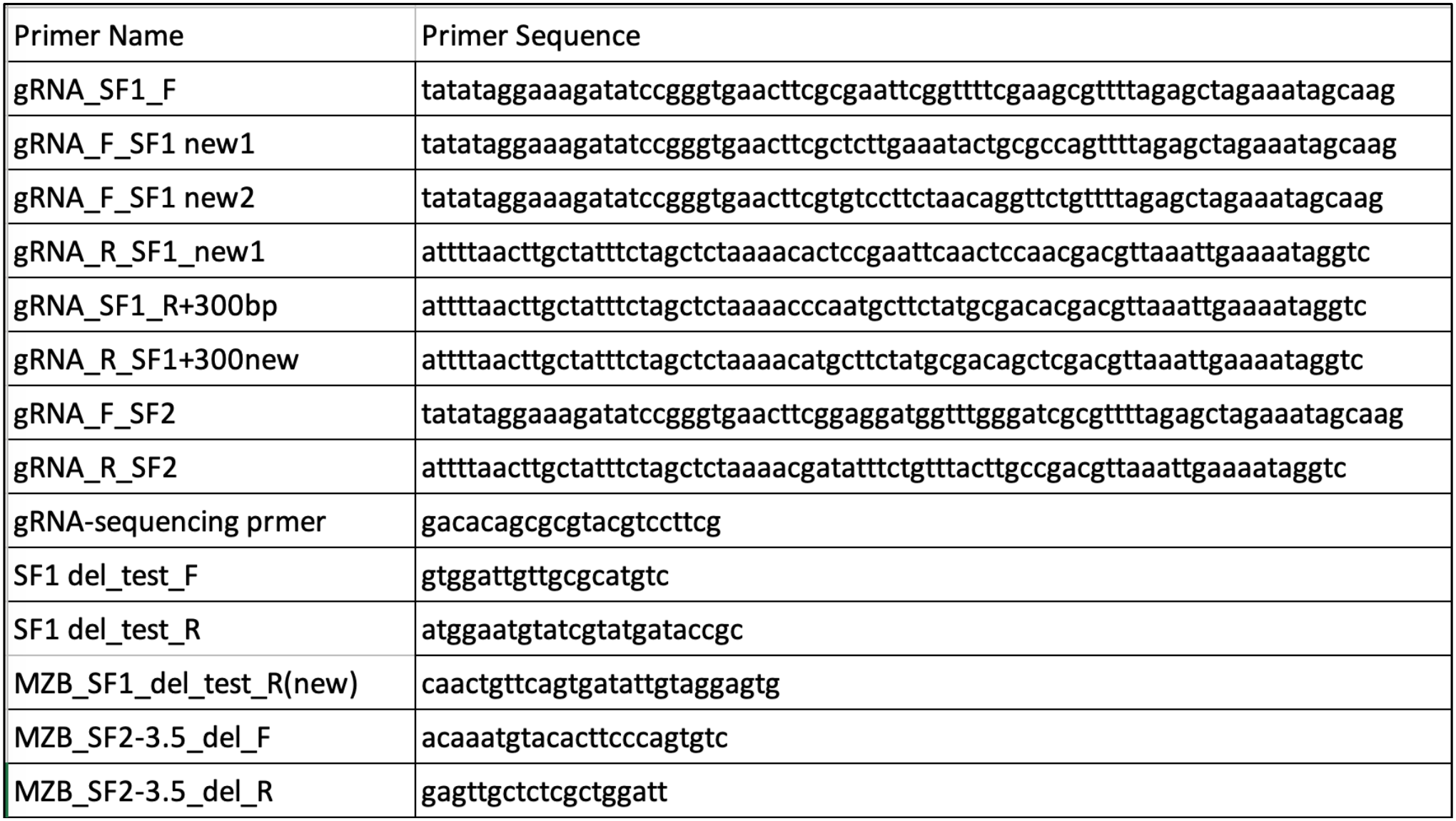

**Table S2.**

| **Element / Aliases** | **dm6 Coordinates (chr3R)** | **Expression / Timing** | **Promoter Preference Studied?** | **Promoter Preference in SF1KO** | **Promoter Preference in SF2KO** |
|---|---|---|---|---|---|
| **ftz core promoter** | ~200 bp at/flanking ftz TSS; [User-verified TSS] [35, 40] | — | Classical TATA-dependent type I promoter. | --- | --- |
| **Scr core promoter + tethering element (RB isoform primary anchor)** | +500bp - 450bp flanking Scr RA TSS [35] [23, 24] | — | TATA-less, DPE-dependent - canonical Hox-gene core promoter. Adding TATA to Scr promoter converts T1 → ftz targeting [35, 46] | --- | --- |
| **Promoter proximal/ Intron 1 labial and T1 enhancers (L/T1p)** | 8.5/2.9 kb R-B fragment; overlapping with Scr promoters, PTE and 1st intron [23, 24, 35] | Embryonic labial (stage 7) and prothorax (T1) stages 8-9; T1 leg disc [24] | NA | S7: no interaction, S9: hijacked by ftz,S11: activating Scr, or shared between ftz and Scr | S7-11: activating Scr, or shared between ftz and Scr |
| **Scr distal early enhancer (EE)** | ~ -36 kb, 2.1 kb fragment [30] | Posterior head (labial) and/or anterior prothorax (T1) in stage 5 embryos [30] | NA | Bypass of EE disrupted, Early Scr stripe lost | Bypass of EE disrupted, Early Scr stripe lost. |
| **Scr distal labial and T1 enhancers (L/T1d)** | ~ -25 kb, 3.8 kb fragment [23, 24, 35, 36] | Posterior head (labial) stages 5-6, and anterior prothorax (T1) during gastrulation (stage 8) to germ band retraction [23, 24, 35, 36] | Preferentially activates Scr-CAT over ftz-lacZ. Requires 450 bp Scr PTE. Specificity = tethering + insulator topology, not intrinsic TATA/DPE distinction [23, 24, 35, 36] | Bypass of L/T1p disrupted. Labial/T1 expression by these enhancers lost. | Bypass of L/T1p disrupted. Labial/T1 expression by these enhancers lost. S9-11: activating ftz (“hijack”) |
| **Zebra element (Z)** | Early element; ~740 bp, immediately 5′ of ftz TSS, 6,863,584–6,864,324 [40, 53] | Establishes all 7 pair-rule stripes in blastoderm (stage 5) [22, 54] | No TATA vs. DPE minigene swap ftzΔZ affects stripe 4 only [54] | Stages 5-6: shared between ftz and Scr, repressed in abdominal region | Stages 5-6: largely blocked by remaining SF1, repressed in abdominal region |
| **Ftz DE** | ~1.25 kb; 3′ of ftz transcription unit; between SF2 insulator and T1 enhancer, ~6,866,224–6,867,474 [36] | ftz stripes 1 and 5 only (flanking the central Kr-expressing domain). Early blastoderm (stages 5-6) | Selectively activates ftz-lacZ; fails to activate Scr-CAT even when Scr PTE is present [36] | Stages 5-7: expression overlaps with Z, shared between ftz and Scr due to loss of SF1 | Stages 5-7: activating ftz, not activating Scr due to the remaining SF1. |
| **AE1 / UPS, (Autoregulatory element; part of upstream element) (A)** | ~2.6 kb Kpn I–Xba I fragment; most distal ftz enhancer in 10 k ~6,858,324–6,860,924 [calc] [55, 56] | Late blastoderm → germ-band elongation (stages 7-9). Maintains 7-stripe pattern after establishment via Ftz autoregulation [54] | preferentially activates ftz (TATA) over Scr (TATA-less/DPE) in minigene transgenic assays. Swapping TATA into Scr promoter converts AE1 specificity to Scr [46, 57] | Stages 7-8: Shared between ftz and Scr due to loss of SF1 | Stages 7-8: activating ftz, not activating Scr due to the remaining SF1. |
| **N enhancer, (Neurogenic element) (N)** | Between AE1/UPS and zebra element within 10 kb Kpn I rescue fragment, ~6,860,924–6,862,924 [40, 54] | CNS neurons in the developing nervous system. Active post-blastoderm (stages 10-14) [40, 42] | NA | Activating ftz but not Scr | Activating ftz but not Scr |
| **VM enhancer, (visceromesoderm enhancer) (VM)** | 5.5kb H3 fragment overlapping with 8.5 kb B-RI Scr promoter/PTE and L/T1 [23, 24] | Visceromesoderm, foregut at stages 13-15. [23, 24] | NA | Activating Scr but not Scr | Activating Scr but not ftz |

**Figure S1.**
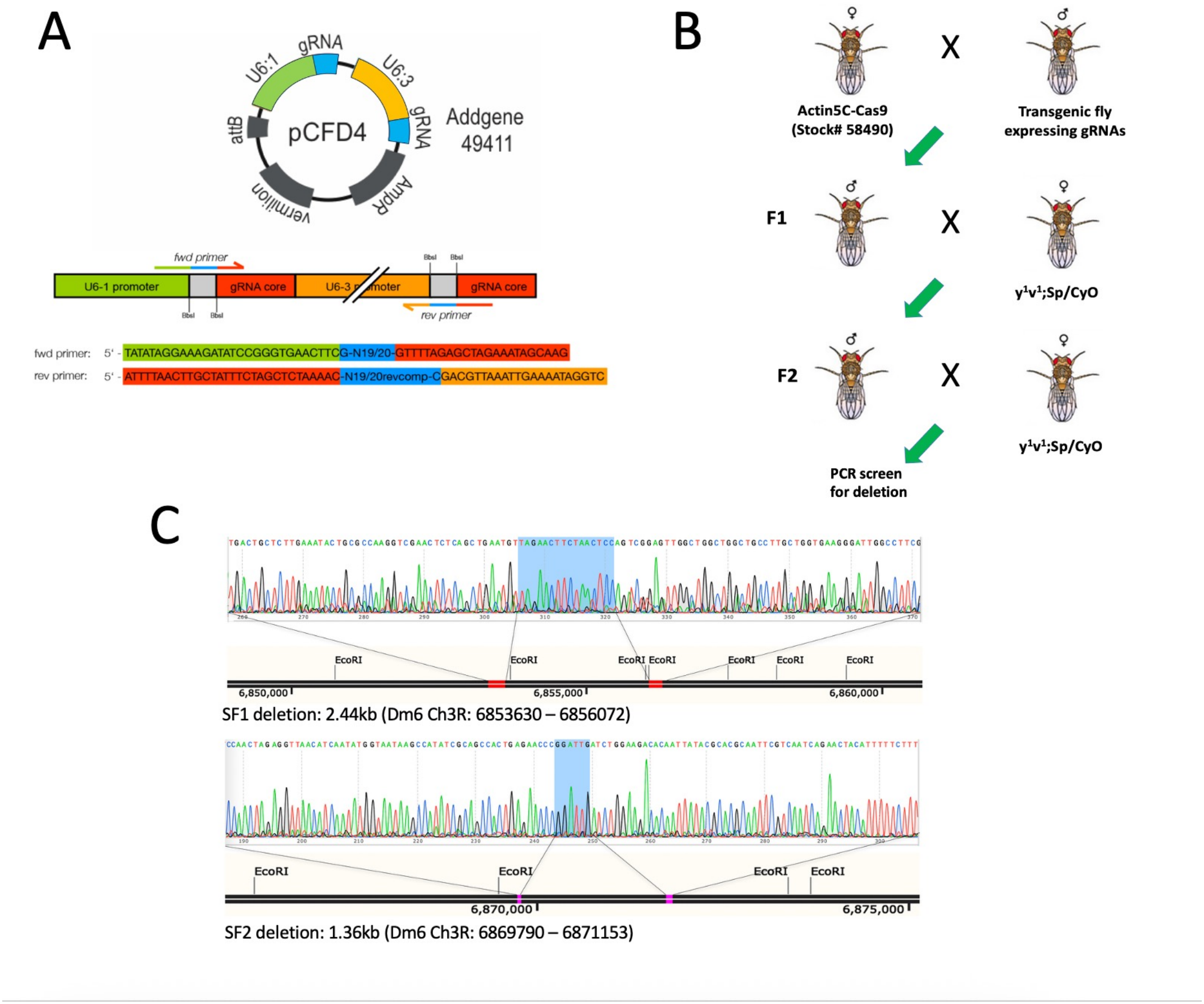
CRISPR/Cas deletion of SF1 and SF2 boundary elements. A. Map of pCFD4 vector (Addgene 49411) for gRNA expression. Below: sequences around BbsI ligation-free insertion sites from U6-1 and U6-3 promoters. B. Genetic scheme for generating and screening deletion mutants (for details, see methods). C. Sequences of genomic DNA flanking SF1 and SF2 deletion sites.

**Figure S2.**
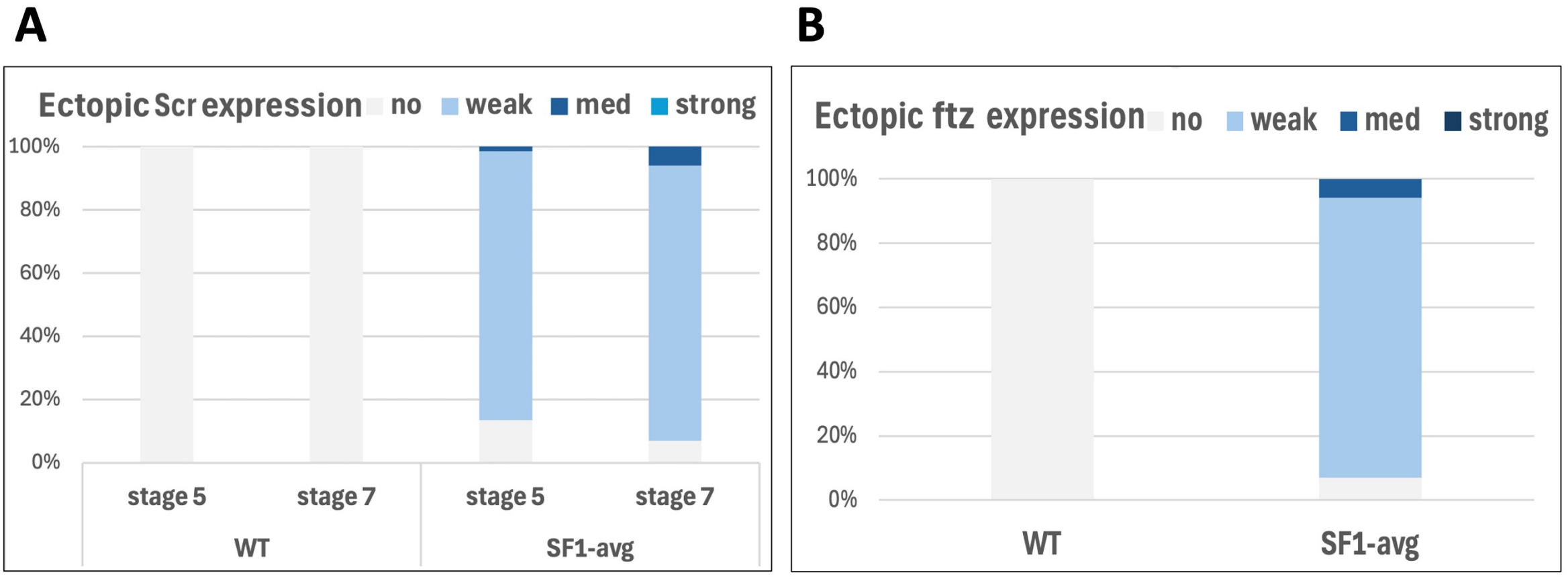
Quantitation of ectopic expression of Scr and ftz in SF1 mutant embryos. A. Ectopic expression of Scr at stage 5 (left, zebra pattern) and stage 7 (right, AE1 pattern) in wild-type (left half) and SF1 mutant (right half) embryos detected by whole-mount RNA in situ hybridization. SF1-avg: staining levels in multiple lines of SF1 mutants were averaged. B. Ectopic expression of ftz in labial and T1 segments in stage 9 wild-type (left) and SF1 mutant (right) embryos. SF1-avg: staining levels in multiple lines of SF1 mutants were averaged. See methods for details of quantitation and assigned expression levels.

**Figure S3.**
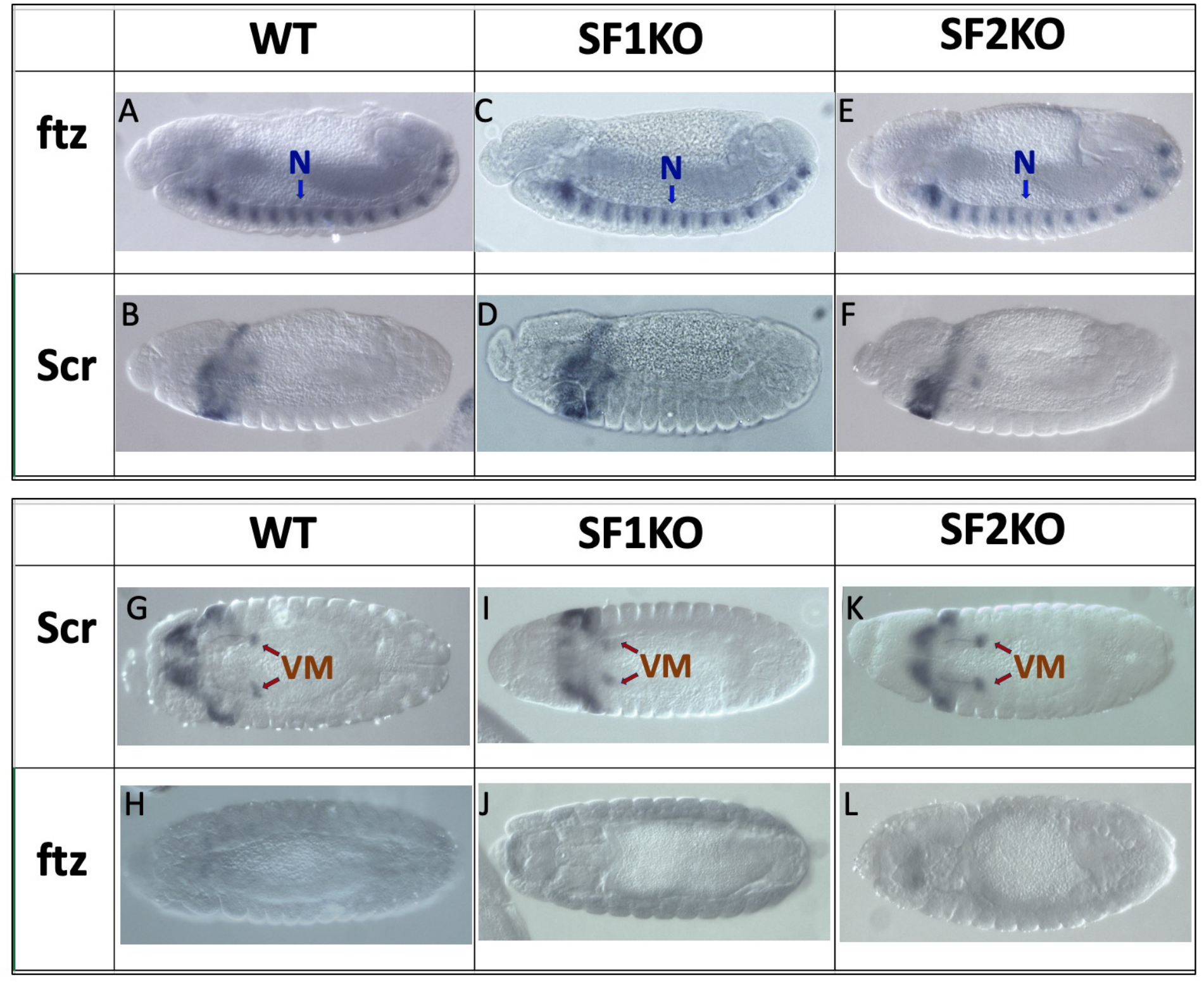
Activities of Scr and ftz late enhancers are unaffected by SF1 and SF2 deletions. Whole-mount RNA in situ hybridization showing wild-type (left), SF1 mutant (middle), and SF2 mutant (right) embryos. First row: side views of stage 13 embryos showing the N enhancer-driven ftz expression in the CNS of wild-type (A), SF1 (C), and SF2 (E) embryos. Second row: same-age embryos showing Scr expression specifically in the labial/T1 segments and not in the CNS in wild-type (B), SF1 (D), and SF2 (F) embryos. Third row: dorsal view of stage 15 embryos showing the VM enhancer-driven Scr expression in the visceromesoderm in wild-type (G), SF1 (I), and SF2 (K) embryos. Fourth row: same-age embryos showing no ftz expression in the visceromesoderm of wild-type (H), SF1 (J), and SF2 (L) embryos.

**Figure S4.**
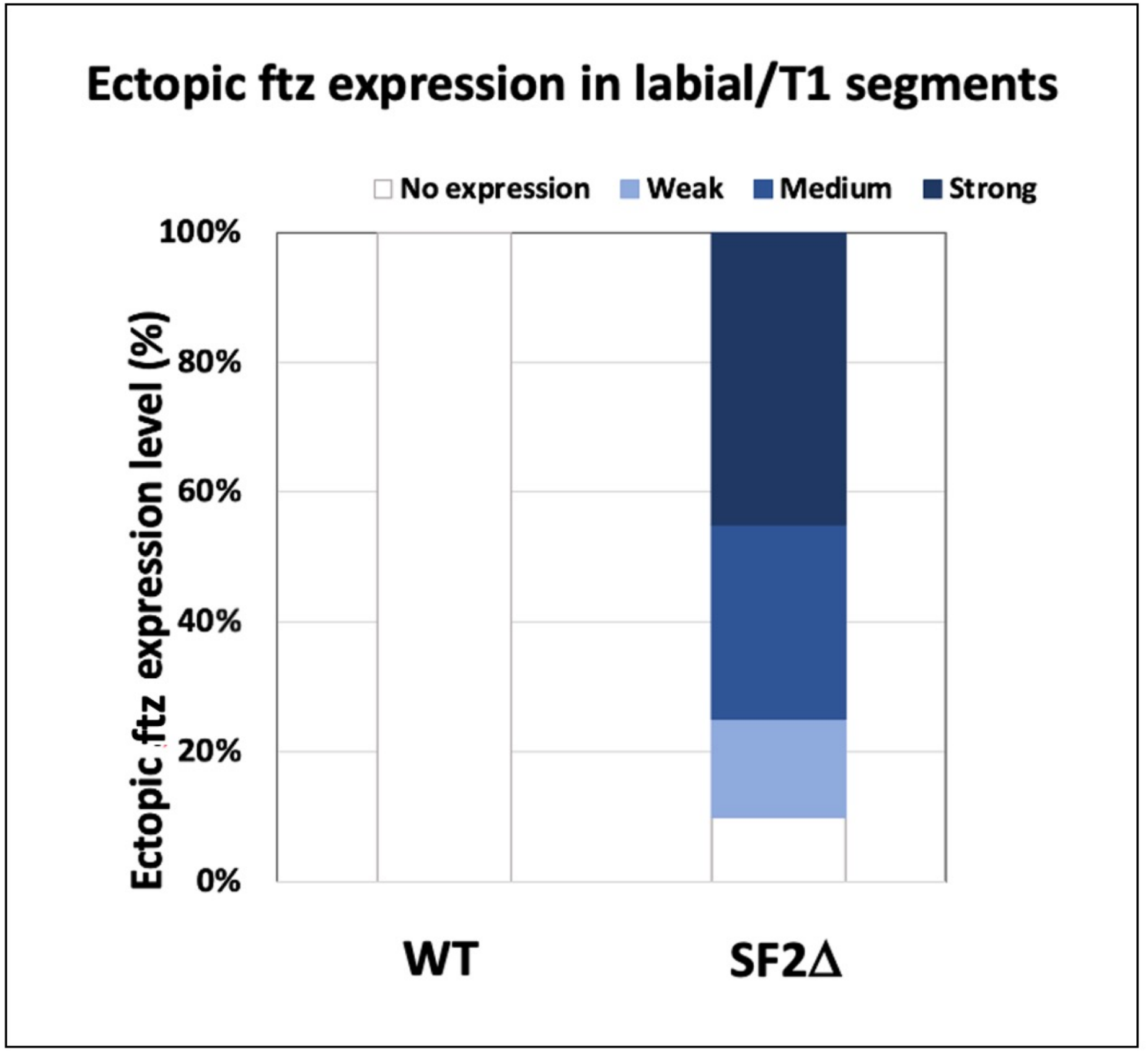
Quantitation of ectopic expression of ftz in the labial and T1 segments in wild-type (left) and SF2 mutant (right) embryos. See methods for details of quantitation and assigned expression levels.

